# Exonuclease TOE1 is a molecular switch for glycoRNA biogenesis

**DOI:** 10.64898/2026.12.01.770701

**Authors:** Xiang Li, Mei Liu, Yisong Qian, Amgad Benkhadra, Yong Li, Haoyue Dong, Noor Yousaf, Tianhua Lei, Zhi-Sheng Jiang, Paula Monaghan-Nichols, Yuan Ma, Hillary McGraw, Mingui Fu

## Abstract

Glycosylated RNAs (glycoRNAs) are an emerging class of cell-surface molecules involved in immune recognition and intercellular communication, yet the mechanisms controlling their biogenesis remain elusive. Here, we identify the 3′–5′ exonuclease TOE1 as a molecular switch regulating glycoRNA production. Genetic depletion or deletion of TOE1 markedly suppresses glycoRNA expression, whereas restoration of catalytically active TOE1 rescues glycoRNA abundance. Disruption of Cajal bodies similarly abolishes efficient glycoRNA production, linking nuclear RNA maturation to this pathway. In zebrafish, *toe1* deficiency reduces glycoRNA expression and is accompanied by impaired cerebellar development and innate immune responses. Heterozygous *Toe1* mice also exhibit diminished glycoRNA abundance and cerebellar abnormalities. Conversely, pharmacological modulation of TOE1 with the Cys80-targeting compound WX-02-33 enhances glycoRNA expression in a Cajal body-dependent manner. Together, these findings establish TOE1 as a conserved, pharmacologically tunable regulator of glycoRNA biogenesis and reveal an unexpected connection between nuclear RNA maturation and cell-surface glycosylation.

## INTRODUCTION

Glycosylated RNAs (glycoRNAs) represent a previously unrecognized class of glycoconjugates in which small noncoding RNAs are modified with glycans and displayed on the surface of living cells (1). Their discovery expanded the molecular repertoire of the glycocalyx beyond proteins and lipids and revealed a new interface between RNA biology and glycobiology. Emerging studies implicate glycoRNAs in immune recognition, cell–cell communication, host–pathogen interactions, and receptor-mediated signaling (1–13). Recent identification of 3-(3-amino-3-carboxypropyl)uridine (acp3U) as a glycan attachment site has begun to illuminate the chemistry of RNA glycosylation (14). Nevertheless, a fundamental question remains unanswered: how are glycoRNAs generated, and what determines whether a cellular RNA becomes a substrate for glycosylation?

A striking feature of glycoRNAs is their enrichment for small noncoding RNA species, including small nuclear RNAs (snRNAs), small nucleolar RNAs (snoRNAs), and related RNA fragments (15). These RNAs undergo extensive processing and ribonucleoprotein assembly before acquiring their mature structures. In particular, spliceosomal snRNAs follow a highly coordinated maturation pathway involving nuclear export, cytoplasmic Sm protein assembly, nuclear re-import, and final processing within Cajal bodies (16–18). These membraneless nuclear compartments coordinate RNA maturation, modification, and ribonucleoprotein assembly, raising the possibility that they also participate in generating glycosylation-competent RNA substrates.

TOE1 is a conserved 3′–5′ exonuclease responsible for trimming immature snRNA 3′ ends and maintaining snRNA quality control (19–25). Its association with Cajal bodies and essential role in snRNA maturation make TOE1 a candidate regulator of glycoRNA biogenesis. Moreover, pathogenic mutations in human TOE1 cause pontocerebellar hypoplasia type 7 (PCH7, 26-28), highlighting its physiological importance in neural development. Whether TOE1-dependent RNA processing also governs glycoRNA production, however, has not been investigated.

Here, we identify TOE1 as a central regulator of glycoRNA biogenesis. We show that Cajal body integrity is required for efficient glycoRNA production and that TOE1 catalytic activity controls glycoRNA abundance in human cells. Genetic disruption of TOE1 suppresses glycoRNA expression and is accompanied by impaired immune-cell adhesion. Studies in zebrafish and mice further demonstrate that TOE1 deficiency alters glycoRNA abundance in vivo and is associated with neurodevelopmental and inflammatory abnormalities. Conversely, pharmacological modulation of TOE1 enhances glycoRNA expression in a Cajal body-dependent manner. These findings support a model in which TOE1-dependent RNA maturation functions as a regulatory checkpoint connecting nuclear RNA processing to the generation of cell-surface glycoRNAs.

## RESULTS

### Cajal bodies provide a critical regulatory hub for glycoRNA biogenesis

The enrichment of small noncoding RNAs among identified glycoRNAs prompted us to investigate whether nuclear RNA maturation contributes to glycoRNA biogenesis. Because Cajal bodies coordinate the maturation and assembly of several classes of small RNAs, we first compared published Cajal body-associated RNA profiles with identified glycoRNA species. Among 190 Cajal body-associated RNAs and 34 previously identified glycoRNAs (15), 31 glycoRNAs (91.2%) were also present in the Cajal body-associated RNA dataset (**Figure 1A**). Only three glycoRNAs were not represented among these RNAs. This extensive overlap suggested a potential functional relationship between Cajal body-associated RNA processing and glycoRNA production.

**Figure 1.**
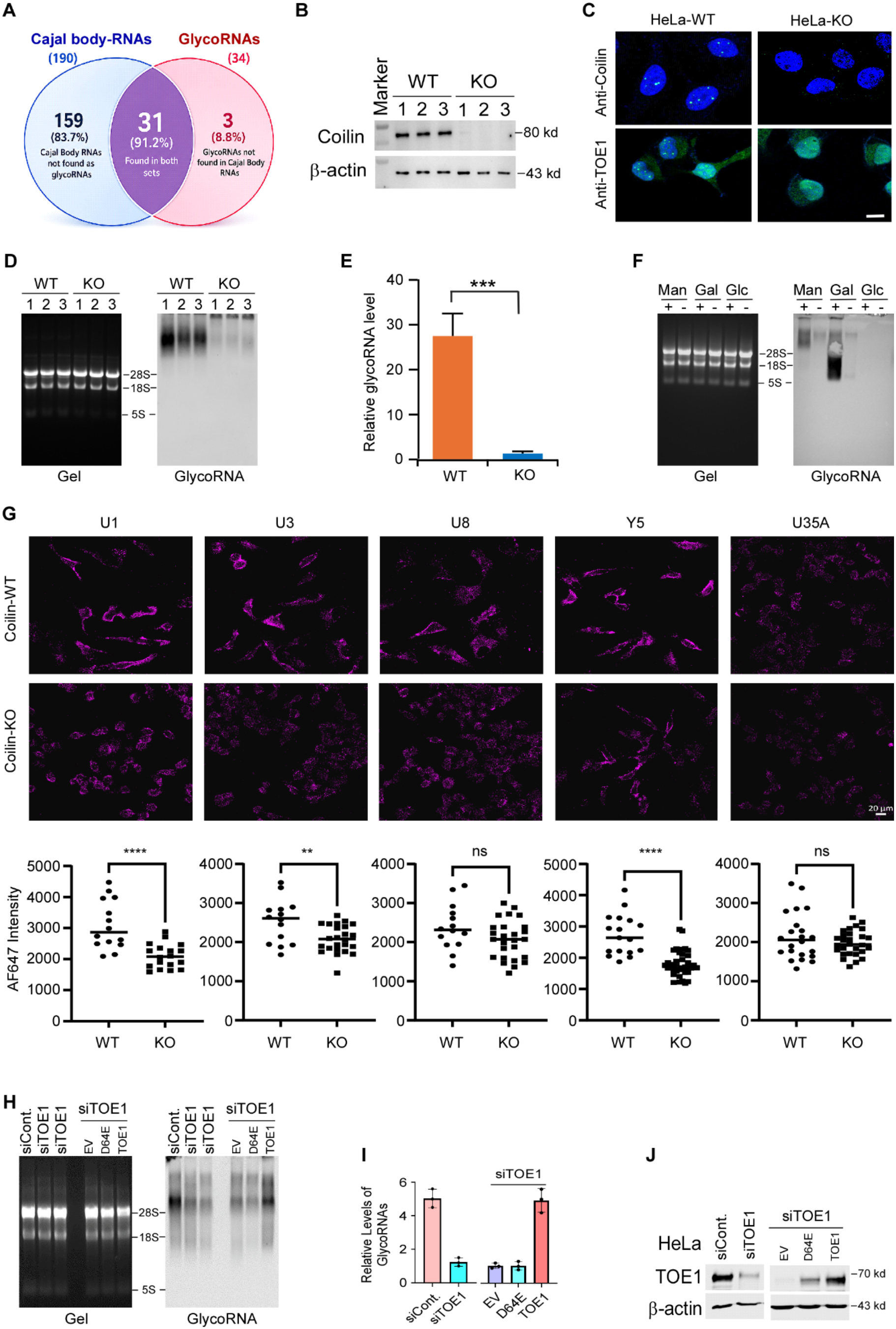
Cajal body integrity and TOE1 exonuclease activity are essential for glycoRNA biogenesis. **(A)** Venn diagram showing the overlap between Cajal body-associated RNAs (n = 190) and glycoRNAs (n = 34). **(B)** Immunoblot analysis confirming coilin deletion in three independent coilin-knockout (KO) HeLa cell samples. β-actin serves as a loading control. **(C)** Immunofluorescence staining of coilin and TOE1 in wild-type (WT) and coilin-knockout (KO) HeLa cells. **(D&E)** RNA gel electrophoresis (left) and lectin-based detection (LBD; right) showing reduced glycoRNA expression in coilin-KO HeLa cells (D). Quantitative analysis of relative glycoRNA levels in WT and KO HeLa cells. ***P<0.001. **(F)** Coilin-WT (**+**) and coilin-KO (**-**) HeLa cells were labeled with Ac4ManNAz (**Man**), Ac4GalNAz (**Gal**) or Ac4GlcNAz (**Glc**) for 24 h. RNA gel electrophoresis and click-chemistry detection showing reduced glycoRNA abundance in coilin-KO cells. **(G)** Representative images and quantitative of cell-surface U1, U3, U8, Y5, and U35A glycoRNAs in WT and coilin-KO HeLa cells detected by ARPLA assay. **(H-J)** RNA gel electrophoresis and LBD analysis showing reduced glycoRNA expression following siRNA-mediated TOE1 depletion in HeLa cells (**H**). Quantification of relative glycoRNA abundance following TOE1 knockdown (**I**) and immunoblot analysis of TOE1 expression following knockdown and rescue with wild-type TOE1 or the catalytically inactive D64E mutant (**J**).

To determine whether Cajal body integrity is required for glycoRNA biogenesis, we examined wild-type (WT) and coilin-knockout (KO) HeLa cells. Coilin is a major structural organizer of Cajal bodies, and its deletion disrupts their assembly (29, 30). Immunoblotting confirmed loss of coilin protein in KO cells (**Figure 1B**). Immunofluorescence microscopy further demonstrated that coilin formed discrete nuclear structures in WT cells, whereas these structures were absent following coilin deletion (**Figure 1C**). Notably, TOE1, which normally exhibits nuclear localization with enrichment in Cajal bodies, displayed an altered nuclear distribution in coilin-KO cells. These observations indicated that coilin deficiency disrupts the subnuclear organization of TOE1.

We next assessed whether disruption of Cajal bodies affects glycoRNA abundance. Total RNA was isolated from WT and coilin-KO HeLa cells and analyzed by gel electrophoresis and lectin-based detection (LBD, ref.31). Although total RNA profiles were broadly comparable between genotypes, glycoRNA signals were markedly diminished in coilin-KO cells (**Figure 1D&E**). We further used matabolic probes labeling glycoRNAs in both WT and coilin-KO HeLa cells. The results showed that the expression of both Ac4ManNAz-labeled glycoRNA-L and Ac4GalNAz-labeled glycoRNA-S were impaired in coilin-KO cells, suggesting that the RNA substrates for glycoRNA-L and glycoRNA-S must be processed in Cajal bodies (**Figure 1F**). Similar reductions were observed in coilin-deficient mouse embryonic fibroblasts (**Extended data for Figure 1D**), indicating that the requirement for coilin is not restricted to a single human cell line.

To investigate whether coilin deletion also affects individual glycoRNA species at the cell surface, we performed ARPLA detection of U1, U3, U8, Y5, and U35A glycoRNAs (2). The U1, U3 and Y5 glycoRNA-associated signals were readily detected in WT HeLa cells but were substantially reduced following coilin deletion (**Figure 1G**). The reduction across multiple RNA species suggested that Cajal body disruption affects a shared upstream process rather than a single glycoRNA species.

Together, these findings demonstrate that coilin-dependent Cajal body organization is required for efficient glycoRNA expression and suggest that nuclear RNA maturation provides an important regulatory step in glycoRNA biogenesis.

### TOE1 exonuclease activity controls glycoRNA production

Having established a requirement for Cajal body integrity, we next sought to identify the RNA-processing machinery responsible for glycoRNA production. TOE1 was of particular interest because it is a conserved 3′–5′ exonuclease that participates in the final maturation of spliceosomal snRNAs and is enriched in Cajal bodies (19–21). We therefore hypothesized that TOE1-dependent RNA processing may regulate the availability of RNA substrates for glycosylation.

To test this hypothesis, we first depleted TOE1 in HEK293T cells using small interfering RNA (siRNA). Immunoblotting confirmed efficient reduction of TOE1 protein relative to control siRNA-treated cells (**Extended data for Figure 1C**). Total RNA isolated from control and TOE1-depleted cells displayed broadly comparable electrophoretic profiles, indicating that TOE1 depletion did not cause an overt loss of bulk cellular RNA. In contrast, LBD analysis revealed a pronounced reduction in glycoRNA abundance following TOE1 knockdown (**Extended data for Figure 1A&B**). These findings suggested that TOE1 regulates glycoRNA expression without causing a corresponding global reduction in cellular RNA abundance.

We next investigated whether the catalytic activity of TOE1 is required for this effect. TOE1 contains conserved catalytic residues, including D64 and E66, that are important for its exonuclease function (19). We performed rescue experiments in HeLa cells following siRNA-mediated depletion of endogenous TOE1. GlycoRNA abundance was markedly reduced in TOE1-depleted cells expressing empty vector, consistent with the initial knockdown experiments. Re-expression of WT TOE1 restored glycoRNA signals to levels approaching those observed in control cells. In contrast, expression of catalytically inactive TOE1 (TOE1D64E) failed to restore glycoRNA abundance (**Figure 1H&I**). Immunoblotting verified TOE1 depletion and expression of the introduced TOE1 constructs (**Figure 1J**).

These findings establish a functional requirement for TOE1 catalytic activity in maintaining glycoRNA abundance. Importantly, the contrasting effects of TOE1 depletion and WT TOE1 restoration support the concept that TOE1-dependent RNA processing acts as a regulatory checkpoint controlling glycoRNA production. Because TOE1 is known to remove immature 3′ extensions from snRNAs, our findings further suggest that RNA 3′-end maturation may influence whether small RNAs become competent for glycosylation. Although direct processing of glycoRNA precursors by TOE1 remains to be demonstrated, these experiments identify TOE1 exonuclease activity as a critical determinant of glycoRNA expression.

### Genetic deletion of TOE1 suppresses cell-surface glycoRNAs and monocyte adhesion

To determine whether TOE1 regulates glycoRNA expression in immune cells, we generated TOE1-knockout (KO) THP-1, a human monocytic cell line, using CRISPR–Cas9 genome editing. Two independent TOE1-KO clones were established, and loss of TOE1 protein was confirmed by immunoblotting (**Extended data for Figure 2C**). We first examined total glycoRNA abundance in WT and TOE1-KO THP-1 cells. RNA gel electrophoresis revealed broadly comparable total RNA profiles across WT and KO clones. However, RNA-optimized periodate oxidation and aldehyde labeling (rPAL) analysis demonstrated a pronounced reduction in glycoRNA signals in both independent TOE1-KO clones (**Extended data for Figure 2A**). Quantification confirmed substantially diminished glycoRNA abundance following TOE1 deletion (**Extended data for Figure 2B**). These findings extended our siRNA-based observations and demonstrated that genetic ablation of TOE1 consistently suppresses glycoRNA expression.

**Figure 2.**
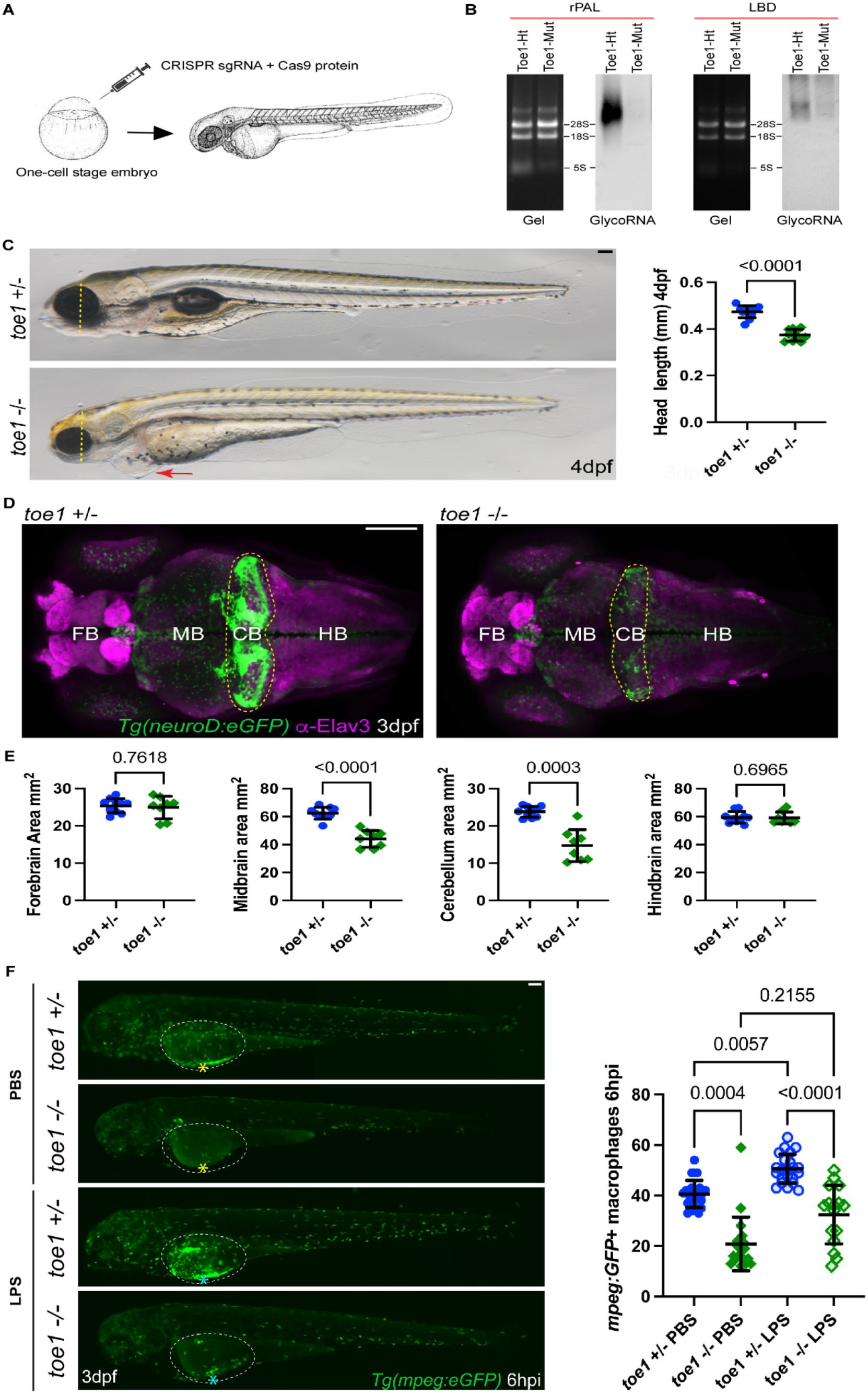
TOE1 deficiency impairs glycoRNA biogenesis, brain development and innate immune response in zebrafish. **(A)** Schematic of CRISPR–Cas9-mediated generation of *toe1*-mutant zebrafish. **(B)** RNA gel electrophoresis and glycoRNA detection by RNA-based proximity labeling (rPAL) and lectin-based detection (LBD), showing reduced glycoRNA abundance in *toe1* mutants. **(C)** Representative images of *toe1* heterozygous (*toe1*+/−) and homozygous (*toe1*−/−) embryos at 4 days post-fertilization (dpf), with quantification of head length. The red arrow indicates pericardial edema. **(D)** Representative fluorescence images of developing zebrafish brains at 3 dpf, visualized using Tg(*neuroD*) (green) and anti-Elav3 staining (magenta). The cerebellum is outlined in yellow. FB, forebrain; MB, midbrain; CB, cerebellum; HB, hindbrain. Scale bars=100μm. **(E)** Quantification of forebrain, midbrain, cerebellum, and hindbrain areas in *toe1*+/− and *toe1*−/− embryos. TOE1 deficiency significantly reduces midbrain and cerebellar areas.Data are presented as mean ± SD. P values are indicated in the graphs. **(F)** Representative fluorescence images and quantification of Tg(*mpeg*)-positive macrophages in heterozygous (*toe1*+/−) and homozygous (*toe1*−/−) embryos following PBS or LPS injection at 3 days post-fertilization (dpf). Macrophages were quantified at 6 hours post-injection (hpi).

Because glycoRNAs are displayed on the extracellular surface, we next investigated whether TOE1 deletion affects cell-surface glycoRNA-associated signals. WT and TOE1-KO THP-1 cells were stained with biotinylated Siglec-5 followed by Alexa Fluor 488-conjugated streptavidin. We previously reported that the cell surface glycoRNAs on THP1 cells are recognized by Siglec-5 (7). Fluorescence microscopy revealed strong cell-surface-associated staining in WT cells, whereas fluorescence was markedly reduced in TOE1-KO cells. Flow cytometric analysis independently confirmed a substantial reduction in Siglec-5-associated fluorescence following TOE1 deletion (**Extended data for Figure 2D**). Together, these findings indicated that TOE1 is required to maintain normal levels of cell-surface glycoRNA-associated structures.

We next examined the functional consequences of TOE1 deficiency using a leukocyte–endothelial adhesion assay. WT and TOE1-KO THP-1 cells were incubated with activated human umbilical vein endothelial cell (HUVEC) monolayers, and adherent cells were visualized by fluorescence microscopy. WT THP-1 cells exhibited robust adhesion to activated endothelial cells, whereas TOE1-KO cells displayed markedly diminished attachment (**Extended data for Figure 2E**). Quantitative analysis revealed a significant reduction in adherent TOE1-KO cells compared with WT controls (P < 0.001; **Extended data for Figure 2F**).

These findings demonstrate that genetic deletion of TOE1 suppresses glycoRNA expression in human monocytes and is accompanied by impaired leukocyte–endothelial adhesion. Although the adhesion phenotype may involve additional TOE1-dependent pathways, the concurrent reduction in cell-surface glycoRNA-associated staining supports a potential functional relationship between TOE1-dependent glycoRNA biogenesis and immune-cell interactions.

### TOE1 deficiency impaires glycoRNA biogenesis and disrupts cerebellar development in zebrafish

To establish whether TOE1 controls glycoRNA biogenesis in vivo, we generated a zebrafish *toe1* mutant using CRISPR–Cas9 genome editing. Two single-guide RNAs (sgRNAs) targeting exon 1 of *toe1* (NM_001256682) were co-injected with Cas9 protein into one-cell-stage embryos (**Figure 2A**). Injected founder fish were raised to adulthood and crossed to generate F1 progeny. PCR-based genotyping identified embryos carrying CRISPR-induced mutations, and genomic sequencing revealed an allele containing a 4-bp deletion and a 33-bp insertion, predicted to introduce a premature termination codon at amino acid 35 (**Extended data for Figure 2G-I**). Immunoblot analysis demonstrated a pronounced reduction in TOE1 protein in mutant embryos, consistent with loss of TOE1 expression (**Extended data for Figure 2J**).

We next examined whether TOE1 deficiency affects glycoRNA production in zebrafish. Total RNA was isolated from control and *toe1*-mutant embryos and analyzed using two complementary glycoRNA detection approaches: rPAL and LBD. Both assays revealed a marked reduction in glycoRNA signals in mutant embryos compared with controls, despite broadly comparable total RNA profiles (**Figure 2B**). The concordant results obtained using independent detection methods indicate that TOE1 is required for normal glycoRNA abundance in a living vertebrate, extending our findings beyond cultured human cells.

We next investigated the developmental consequences of TOE1 deficiency. Homozygous *toe1* mutant larvae exhibited conspicuous morphological abnormalities by 4 days post-fertilization (dpf), including reduced head size and pericardial edema (**Figure 2C**). Quantification revealed significantly shorter head lengths in homozygous mutants than in heterozygous siblings (P < 0.0001). Homozygous mutants subsequently died by 6 dpf, indicating an essential requirement for TOE1 during early zebrafish development.

Because human TOE1 mutations cause pontocerebellar hypoplasia type 7 (PCH7, ref. 26-28), we examined whether *toe1* deficiency preferentially affects cerebellar development. Developing brains were visualized using the Tg(*neuroD:eGFP*) reporter and immunostaining for the pan-neuronal marker anti-Elavl3 (**Figure 2D**). Compared with heterozygous controls, homozygous mutants exhibited pronounced reductions in midbrain and cerebellum areas. Quantitative morphometric analysis confirmed significantly smaller midbrain (P < 0.0001) and cerebellar (P = 0.0003) areas in mutant embryos, whereas forebrain (P = 0.7618) and hindbrain (P = 0.6965) areas were not significantly different (**Figure 2E**), suggesting a specific function for toe1 in neural development.

These findings demonstrate that TOE1 deficiency markedly reduces glycoRNA abundance and selectively disrupts the development of specific brain regions, including the cerebellum. The parallel occurrence of glycoRNA deficiency and neurodevelopmental abnormalities raises the possibility that impaired glycoRNA biogenesis contributes to the broader consequences of TOE1 dysfunction, although a direct causal relationship remains to be established.

### TOE1 deficiency impairs innate immune-cell responses in zebrafish

Given the emerging roles of glycoRNAs in immune recognition and intercellular communication, we next investigated whether TOE1 deficiency affects innate immune responses in zebrafish. We used transgenic Tg(*mpeg:GFP*) embryos, in which macrophages express green fluorescent protein, to visualize macrophage responses following inflammatory stimulation. At 3 dpf, heterozygous and homozygous *toe1* embryos were injected with lipopolysaccharide (LPS) or phosphate-buffered saline (PBS), and macrophage abundance was examined 6 h after injection. In heterozygous embryos, LPS stimulation significantly increased the number of GFP-positive macrophages compared with PBS-injected controls (P = 0.0057). In contrast, homozygous *toe1* mutants exhibited significantly fewer macrophages than heterozygous controls under basal conditions (P = 0.0004). Following LPS injection, macrophage numbers also remained significantly lower in homozygous mutants than in heterozygous embryos (P < 0.0001; **Figure 2F**). These findings indicate that TOE1 deficiency reduces macrophage abundance and alters the cellular response to inflammatory stimulation.

To further investigate innate immune-cell recruitment, we employed a caudal fin injury model. Transgenic embryos expressing Tg(*mpeg:GFP*) and Tg(*lyz:BFP*) were used to visualize macrophages and neutrophils, respectively. Following caudal fin amputation at 3 dpf, immune-cell accumulation near the injury site was assessed 6 h after injury. Heterozygous embryos exhibited robust recruitment of both macrophages and neutrophils, whereas homozygous *toe1* mutants showed substantially fewer immune cells at the wound site (**Extended data for Figure 2K**). Quantitative analysis confirmed significant reductions in both macrophage and neutrophil accumulation in homozygous mutants (P < 0.0001 for each population). Thus, TOE1 deficiency affects multiple components of the innate immune response, including macrophage abundance and inflammatory-cell accumulation following tissue injury.

Together with the reduced glycoRNA expression observed in *toe1*-mutant embryos, these findings support a functional association between TOE1-dependent RNA processing and innate immune-cell responses in vivo. However, because *toe1* mutants exhibit developmental abnormalities and reduced basal macrophage numbers, further studies will be required to distinguish defects in immune-cell development from defects in recruitment or migration.

### TOE1 doseage determines glycoRNA expression in mice

To investigate the physiological role of TOE1 in glycoRNA biogenesis in the mammalian central nervous system, we first examined the distribution of TOE1 and glycoRNAs across different regions of the mouse brain, including the cerebellum, cerebral cortex, hippocampus, thalamus, hypothalamus, olfactory bulb, and brainstem. Total RNAs were isolated from these regions and subjected to LBD. GlycoRNAs were highly detected in cerebral cortex, hipocampus, thalamus, hypothalamus, olfactory bulb and brain stem, but less expressed in cerebellum (**Figure 3A**). To characterize the cellular distribution of TOE1, we performed immunofluorescence staining of brain sections using antibodies against TOE1 and with DAPI nuclear counterstaining. Similar to glycoRNAs, TOE1 immunoreactivity was highly detected in cerebral cortex, hipocampus, thalamus, hypothalamus, olfactory bulb and brain stem, but less expressed in cerebellum (**Figure 3B**). Quantitative analysis showed that the expression of glycoRNAs in brain regions is highly corelated with the expression of TOE1 (**Figure 3C**). Anti-SMI32 staining revealed extensive overlap of TOE1 expression with SIM32-positive Purkinje cells in cerebellum (**Figure 3D**). These observations suggest that TOE1 may participate in RNA processing across multiple cellular compartments of the mammalian brain.

**Figure 3.**
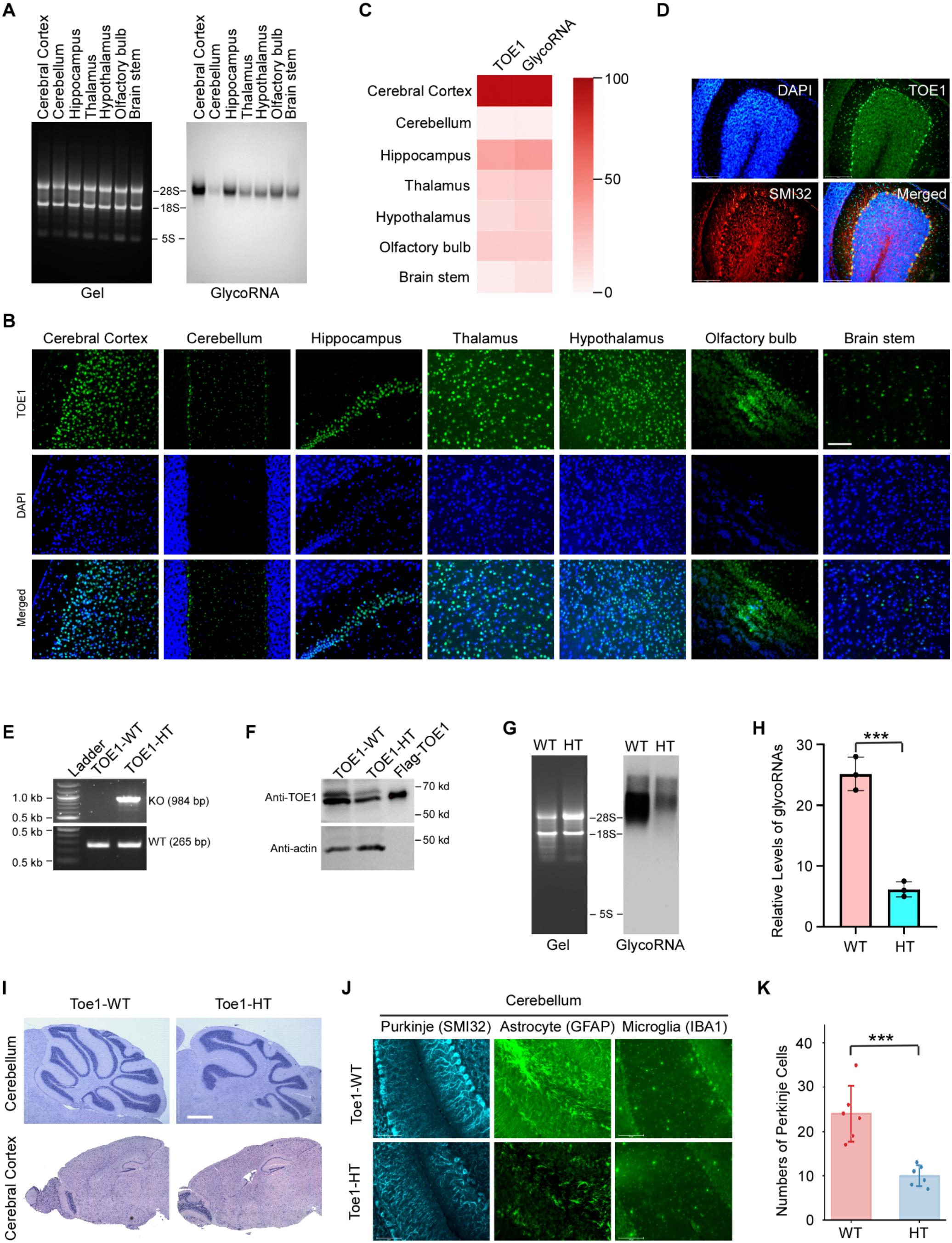
TOE1 dosage determines glycoRNA expression in mice. **(A)** RNA gel electrophoresis and lectin-based detection showing glycoRNA abundance in different brain areas of C57BL/6 mice. **(B)** Images of immunofluorescence staining of TOE1 in tissue sections from C57BL/6 mouse brain. Bar scale=100 μm. **(C)** Quantitative analysis showing correlation of TOE1 expression with glycoRNA expression in mouse brain areas. **(D)** Images of immunofluorescence staining of TOE1 and SMI32 in cerebellum sections from C57BL/6 mice. Bar scale=100 μm. **(E)** PCR genotyping of WT and HT mice showing WT (265 bp) and targeted (984 bp) alleles. **(F)** Immunoblot analysis of TOE1 expression Toe1 HT mice and Flag-TOE1 protein as positive control. β-actin serves as a loading control. (**G&H**) RNA gel electrophoresis (left) and lectin-based detection (LBD; right) showing reduced glycoRNA abundance in the spleen from *Toe1*-HT mice (**G**). Quantification of relative glycoRNA abundance in WT and HT mice (**H**). Data in (**H**) are presented as mean ± SD. N=3, ***P<0.001. **(I)** Representative histological sections showing altered cerebellar morphology in *Toe1*-HT mice compared with WT controls, whereas no obvious differences were observed between the sections of cerebral cortex from WT and HT mice. Bar scale=250 μm. **(J)** Images of immunofluorescence staining of SMI32, GFAP and IBA1 in tissue sections from C57BL/6 mouse cerebellum. Bar scale=100 μm. **(K)** The Purkinje cell numbers were quantified by ImageJ and presented as mean ± SD. N=6, ***P<0.001.

To further determine whether TOE1 regulates glycoRNA biogenesis in vivo, we examined *Toe1* heterozygous knockout (HT) mice and wild-type (WT) littermate controls. Because complete deletion of *Toe1* causes embryonic lethality, heterozygous mice were used to assess the consequences of partial TOE1 deficiency on glycoRNA biogenesis in adult tissues. PCR-based genotyping confirmed the presence of the targeted *Toe1* allele in HT mice, with amplification products corresponding to the WT (265 bp) and targeted (984 bp) alleles (**Figure 3E**). Immunoblotting further demonstrated reduced TOE1 protein expression in HT mice compared with WT littermates (**Figure 3F**). We next isolated total RNA from spleen and examined glycoRNA abundance using LBD. Although the overall RNA electrophoretic profiles were comparable between WT and HT samples, glycoRNA signals were markedly diminished in HT mice (**Figure 3G**). Quantitative analysis revealed an approximately 75% reduction in glycoRNA abundance in HT mice relative to WT controls (**Figure 3H**). These findings indicate that even partial reduction of TOE1 expression is sufficient to substantially impair glycoRNA production in the mouse tissue, suggesting that glycoRNA biogenesis is highly sensitive to TOE1 dosage.

Given the established association between TOE1 mutations and PCH7, we next investigated whether reduced TOE1 expression is accompanied by structural abnormalities in the brain. Histological examination of cerebellar sections revealed differences in cerebellar morphology between WT and HT mice, including apparent alterations in folial architecture and cortical organization (**Figure 3I**). In contrast, examination of cerebral cortical sections did not reveal comparably pronounced gross morphological abnormalities. These observations suggest that the cerebellum may be particularly susceptible to reduced TOE1 expression, consistent with the preferential involvement of cerebellar structures in TOE1-associated neurodevelopmental disease (25).

To further characterize the cellular changes associated with TOE1 deficiency, we performed immunofluorescence staining for neuronal and glial markers in the cerebellum. Staining with SMI32, a marker recognizing nonphosphorylated neurofilament proteins, revealed prominent Purkinje neuron morphology and dendritic processes in WT cerebellar sections (**Figure 3J**). In HT mice, SMI32 staining appeared altered, with differences in the cell numbers and distribution of Purkinje neuron-associated processes, suggesting potential changes in neuronal architecture (**Figure 3J&K**). We next examined astrocytes using GFAP immunostaining. WT cerebellar sections exhibited extensive GFAP-positive processes distributed throughout the cerebellar cortex, whereas HT sections displayed a visibly different staining pattern, with reduced or less extensive GFAP-positive structures in the regions examined. Finally, immunostaining for the microglial marker IBA1 revealed no differences in the distribution and appearance of microglial profiles between WT and HT cerebellum. These observations suggest that partial TOE1 deficiency is associated with alterations in neuronal and glial organization. Quantitative analyses reflects changes in cell abundance of Purkinje and astrocytes in cerebellum between WT and HT mice.

Together, these findings demonstrate that TOE1 is broadly expressed in the mammalian brain and that partial TOE1 deficiency markedly reduces glycoRNA abundance. Importantly, this molecular defect is accompanied by alterations in cerebellar morphology and neuronal and glial staining patterns. Combined with our observations in *toe1*-mutant zebrafish, these results support a conserved requirement for TOE1 in glycoRNA biogenesis and raise the possibility that disrupted TOE1-dependent RNA processing contributes to neurological abnormalities associated with TOE1 deficiency. Whether the observed brain phenotypes are directly caused by impaired glycoRNA biogenesis or reflect additional functions of TOE1 in RNA maturation remains to be determined.

### Pharmacological modulation of TOE1 enhances glycoRNA biogenesis

Our genetic studies established that TOE1 deficiency impaires glycoRNA expression and that restoration of catalytically active TOE1 rescues this phenotype. We next asked whether glycoRNA abundance could also be enhanced by pharmacologically modulating TOE1 activity. Such an approach would provide an independent means of manipulating the pathway and further test the concept that TOE1 functions as a regulatory switch for glycoRNA production.

We examined WX-02-33, a small-molecule ligand targeting TOE1 Cys80 that has been reported to inhibit TOE1-dependent snRNA maturation prevlously in vitro (32), together with its less-active enantiomer, WX-02-13 (**Figure 4A**). The two compounds possess closely related chemical structures but differ in stereochemistry, providing a useful comparison for evaluating their effects on glycoRNA expression. The TOE1 structural model places Cys80 near the region containing the catalytic residues D64 and E66, highlighting the potential relationship between ligand engagement and TOE1 enzymatic function (**Figure 4B**).

**Figure 4.**
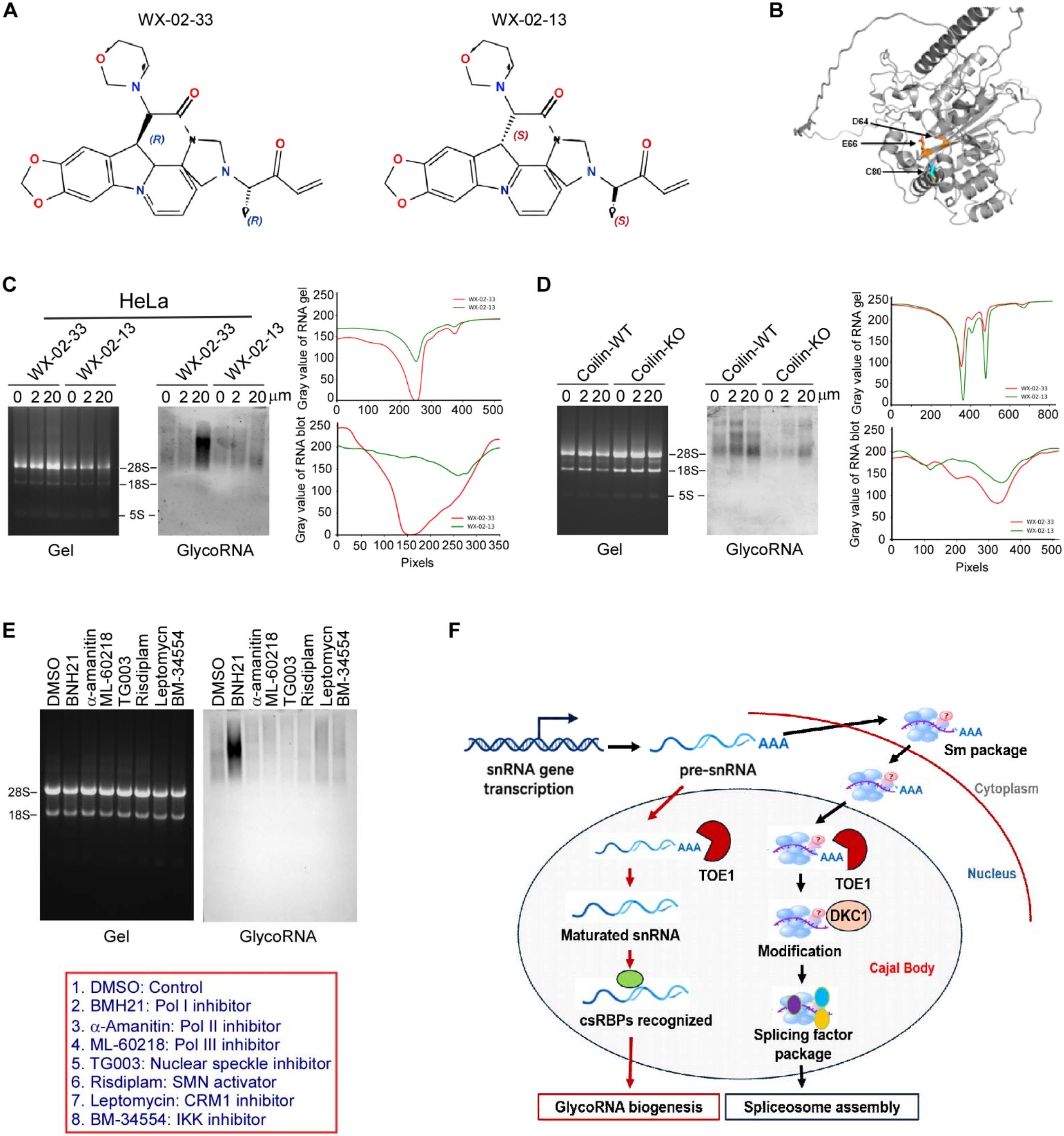
TOE1 ligand enhances glycoRNA biogenesis in a Cajal body-dependent manner. **(A)** Chemical structures of the TOE1-targeting compound WX-02-33 and its less-active enantiomer WX-02-13. **(B)** Structural model of TOE1 showing the catalytic residues D64 and E66 and the WX-02-33-targeted residue C80. **(C)** RNA gel electrophoresis and lectin-based detection showing increased glycoRNA expression in HeLa cells treated with WX-02-33 compared with WX-02-13. **(D)** RNA gel electrophoresis and LBD analysis showing that WX-02-33 enhances glycoRNA expression in coilin-WT but not coilin-KO HeLa cells. **(E)** RNA gel electrophoresis and lectin-based detection showing glycoRNA expression changes in HeLa cells treated with the specific inhibitors or activators as indicated below the image. **(F)** Schemic cartoon showing the possible pathways that TOE1 mediates glycoRNA substrate processing and spliceosome assembly in Cajal body.

To determine whether pharmacological modulation of TOE1 affects glycoRNA production, HeLa cells were treated with increasing concentrations of WX-02-33 or WX-02-13. Total RNA was isolated and analyzed by gel electrophoresis and LBD. WX-02-33 increased glycoRNA signals relative to untreated controls, with a pronounced response observed at the higher concentration tested. In contrast, WX-02-13 produced a substantially weaker effect under comparable conditions (**Figure 4C**). Total RNA profiles remained broadly similar across treatment groups, suggesting that the increased glycoRNA signal was not simply attributable to an overall increase in RNA abundance. Similar results were also observed in U937 and HUVEC cells (**Extended data for Figure 4**).

We next investigated whether the effect of WX-02-33 requires intact Cajal bodies. WT and coilin-KO HeLa cells were treated with WX-02-33, and glycoRNA expression was examined by LBD. In WT cells, WX-02-33 enhanced glycoRNA abundance, consistent with the initial pharmacological experiments. Strikingly, this enhancement was strongly attenuated in coilin-KO cells (**Figure 4D**). These findings indicate that the glycoRNA response to WX-02-33 depends on coilin-associated nuclear organization. The contrasting effects of genetic TOE1 depletion, WT TOE1 rescue, and pharmacological treatment support a model in which TOE1 activity regulates glycoRNA abundance. In this framework, TOE1 deficiency shifts cells toward a glycoRNA-low state, whereas restoration or pharmacological enhancement of TOE1-associated activity favors increased glycoRNA production.

Together, these results identify TOE1 as a pharmacologically modifiable regulator of glycoRNA biogenesis and reveal a requirement for Cajal body integrity in the glycoRNA-enhancing response to WX-02-33. Additional target-engagement and genetic-dependency experiments will be needed to establish whether this response is mediated exclusively through TOE1.

### GlycoRNA biogenesis depends on RNA polymerases II and III but is independent of RNA polymerase I and canonical SMN-mediated snRNP assembly

Finally, we investigated the effects of pharmacological inhibitors targeting RNA polymerases, RNA-processing pathways, and intracellular signaling on glycoRNA expression. As shown in **Figure 4E**, treatment with BMH-21, an RNA polymerase I (Pol I) inhibitor, significantly increased glycoRNA expression. The effect of BMH-21 on glycoRNA expression was further confirmed in dose-depnedent (**Extended data for Figure 4**). In contrast, inhibition of RNA polymerase II (Pol II) with α-amanitin or RNA polymerase III (Pol III) with ML-60218 markedly reduced glycoRNA expression. These findings are consistent with previous reported RNA-sequencing results (15), supporting the notion that glycoRNAs originate from selected small noncoding RNAs, including snRNAs and snoRNAs.

Interestingly, treatment with risdiplam, a modulator of SMN2 splicing that increases SMN protein expression (33), or TG003, a CDC-like kinase inhibitor that affects nuclear speckle-associated RNA processing (34), also significantly suppressed glycoRNA expression. In contrast, treatment with leptomycin B, an inhibitor of CRM1-dependent nuclear export (35), or BMS-345541, an IKK inhibitor, had no detectable effect on glycoRNA expression. These observations suggest that glycoRNA biogenesis may involve a specialized RNA-processing pathway distinct from canonical SMN-dependent snRNP assembly and CRM1-mediated nuclear export.

Given previous evidence that certain precursor snRNAs can enter Cajal bodies for maturation (36), we propose that a subset of pre-snRNAs may undergo TOE1-dependent processing within Cajal bodies, where they are selectively directed toward the glycoRNA biogenesis pathway rather than conventional snRNP assembly (**Figure 4F**).

## DISCUSSION

The discovery of glycoRNAs revealed an unexpected class of glycoconjugates at the cell surface, but the molecular mechanisms governing their biogenesis have remained largely unknown. Here, we identify the conserved exonuclease TOE1 as a critical regulator of glycoRNA production and propose that TOE1-dependent RNA maturation functions as a molecular switch controlling glycoRNA abundance. Genetic depletion or deletion of TOE1 markedly reduces glycoRNA expression, restoration of catalytically active TOE1 rescues production, and pharmacological modulation enhances glycoRNA abundance in a Cajal body-dependent manner. These complementary observations establish a previously unrecognized connection between nuclear RNA processing and glycoRNA biogenesis.

A central implication of our findings is that RNA maturation may determine the availability of substrates for glycosylation. TOE1 mediates the 3′-end processing of immature snRNAs, several of which are represented among identified glycoRNAs. The requirement for TOE1 catalytic activity suggests that RNA processing, rather than TOE1 protein abundance alone, is important for maintaining glycoRNA expression. We propose that TOE1-dependent maturation generates RNA substrates competent for subsequent glycosylation and cell-surface trafficking. In this model, RNA quality control acts upstream of glycan modification, linking the maturation state of small noncoding RNAs to their extracellular functions. Whether TOE1 directly processes glycoRNA precursors or acts through additional RNA-processing pathways remains an important question.

Our findings further identify Cajal body integrity as a critical determinant of glycoRNA abundance. The extensive overlap between Cajal body-associated RNAs and glycoRNAs, together with the marked reduction in glycoRNA expression following coilin deletion, suggests that Cajal body-associated RNA processing contributes to the generation of glycosylation-competent RNA substrates. Cajal bodies coordinate multiple steps of snRNA maturation, modification, and ribonucleoprotein assembly (37–39), providing a plausible regulatory environment for this pathway. Importantly, our data does not establish that glycan attachment occurs within Cajal bodies. Instead, they support a model in which nuclear RNA maturation and glycosylation are functionally connected but may occur in distinct subcellular compartments.

The requirement for TOE1 is conserved across human cells and vertebrate models. In zebrafish, loss of *toe1* markedly reduces glycoRNA abundance and is accompanied by defects in cerebellar development and innate immune-cell responses. In mice, partial TOE1 deficiency is sufficient to reduce glycoRNA expression and is associated with altered cerebellar morphology. Especially TOE1 deficiency in cerebellum lead to significantly decreased Purkinje cell numbers, which is consistent with a recent report that TOE1 is essential for neuronal stem cell differentiation (40). These findings demonstrate the physiological importance of TOE1 dosage and raise the possibility that glycoRNA deficiency contributes to the consequences of TOE1 dysfunction. Given the established association between TOE1 mutations and PCH7, understanding whether impaired glycoRNA biogenesis contributes to neurodevelopmental abnormalities represents an important direction for future investigation.

Our studies also reveal a potential relationship between TOE1-dependent glycoRNA regulation and immune-cell function. TOE1 deletion reduces cell-surface glycoRNA-associated staining and impairs THP-1 monocyte adhesion to activated endothelial cells. Similarly, *toe1*-mutant zebrafish exhibit reduced macrophage and neutrophil accumulation following inflammatory stimulation or tissue injury. These observations are consistent with emerging evidence implicating glycoRNAs in immune recognition and cell–cell interactions (41–46). However, TOE1 participates in multiple RNA-processing pathways (47, 48), and the immune phenotypes observed here cannot yet be attributed exclusively to glycoRNA deficiency.

An important advance is the demonstration that glycoRNA abundance can be pharmacologically enhanced. WX-02-33 increases glycoRNA expression in WT cells, whereas its less-active enantiomer produces a weaker response. The failure of WX-02-33 to enhance glycoRNA abundance in coilin-deficient cells further supports a functional relationship between TOE1-associated activity and Cajal body integrity. Together with the genetic rescue experiments, these findings provide a basis for the molecular-switch model: TOE1-dependent RNA processing regulates the transition between states of low and high glycoRNA abundance. This model does not imply a strictly binary response but instead highlights the sensitivity of glycoRNA production to TOE1 function and cellular context.

Collectively, our findings establish TOE1-dependent RNA maturation as a critical upstream regulator of glycoRNA biogenesis. By linking a canonical nuclear RNA-processing pathway to the production of cell-surface glycosylated RNAs, this study provides a framework for understanding how small noncoding RNAs are prepared for glycosylation. The identification of TOE1 as a genetically and pharmacologically modifiable regulator opens new opportunities to investigate the molecular mechanisms and physiological functions of glycoRNAs in immunity, development, and disease.

## Limitations of the study

Although our study identifies TOE1-dependent RNA maturation as a critical regulator of glycoRNA biogenesis, several limitations remain. First, whether TOE1 directly processes glycoRNA precursors or indirectly regulates their maturation and glycosylation remains unresolved. Second, although Cajal body integrity is required for efficient glycoRNA production, the precise subcellular location and molecular machinery responsible for RNA glycosylation remain unknown. Third, while TOE1 deficiency is associated with impaired immune responses and neurodevelopmental abnormalities in zebrafish and mice, the extent to which these phenotypes are directly attributable to glycoRNA deficiency rather than other TOE1-dependent RNA-processing defects requires further investigation. Finally, although pharmacological modulation of TOE1 enhances glycoRNA expression, its specificity and therapeutic potential remain to be established. Addressing these questions will further define the molecular mechanisms and physiological significance of TOE1-dependent glycoRNA biogenesis.

## RESOURCE AVAILABILITY

### Lead contact

Further information and requests for resources and reagents should be directed to and will be fulfilled by the lead contact, Mingui Fu.

## ACKNOWLEDGMENTS

We wish to thank Dr. David Stanek (Czeck Academy of Sciences) for providing HeLa coilin knockout cell line; Dr. Haoxin Li and Dr. Benjamin Cravatt (Scripps Research) for providing WX-02-33 and WX-02-13; Dr. Xiujuan Zhang and Dr. Jianming Qiu (University of Kansas Medical Center) for providing CRISPR-Cas9-TOE1 KO lentivirus; Dr. Karla Neugebauer (Yale University) for providing MEF coilin-/- cell line, and Dr. Ian de Belle (Ottawa Hospital Research Institute) for providing TOE1-WT and TOE1-D64E plasmids. We also thank Dr. Xiaolan Yao for downloading human TOE1 protein structure from AlphaFold. This work was partially supported by NIH grant AI196378 and UMKC School of Medicine Bridge Fund (M.F).

## AUTHOR CONTRIBUTIONS

Conceptualization, M.F.; Human cell experiments, X. L., M.L., Y.Q., N.Y., Y.L. and M.F.; Zebrafish experiments, A.B. and H.M.; Mice experiments, T.L., M.L., X.L., and M.F.; TOE1 ligand experiments, X.L., M.L., and M.F.; Cell surface glycoRNA detection, H.D. and Y.M.; Providing key reagents, Z-S.J., and P.M-N.; Writing, M.F. and H.M.

---

**Extended Data for Figure 1.**
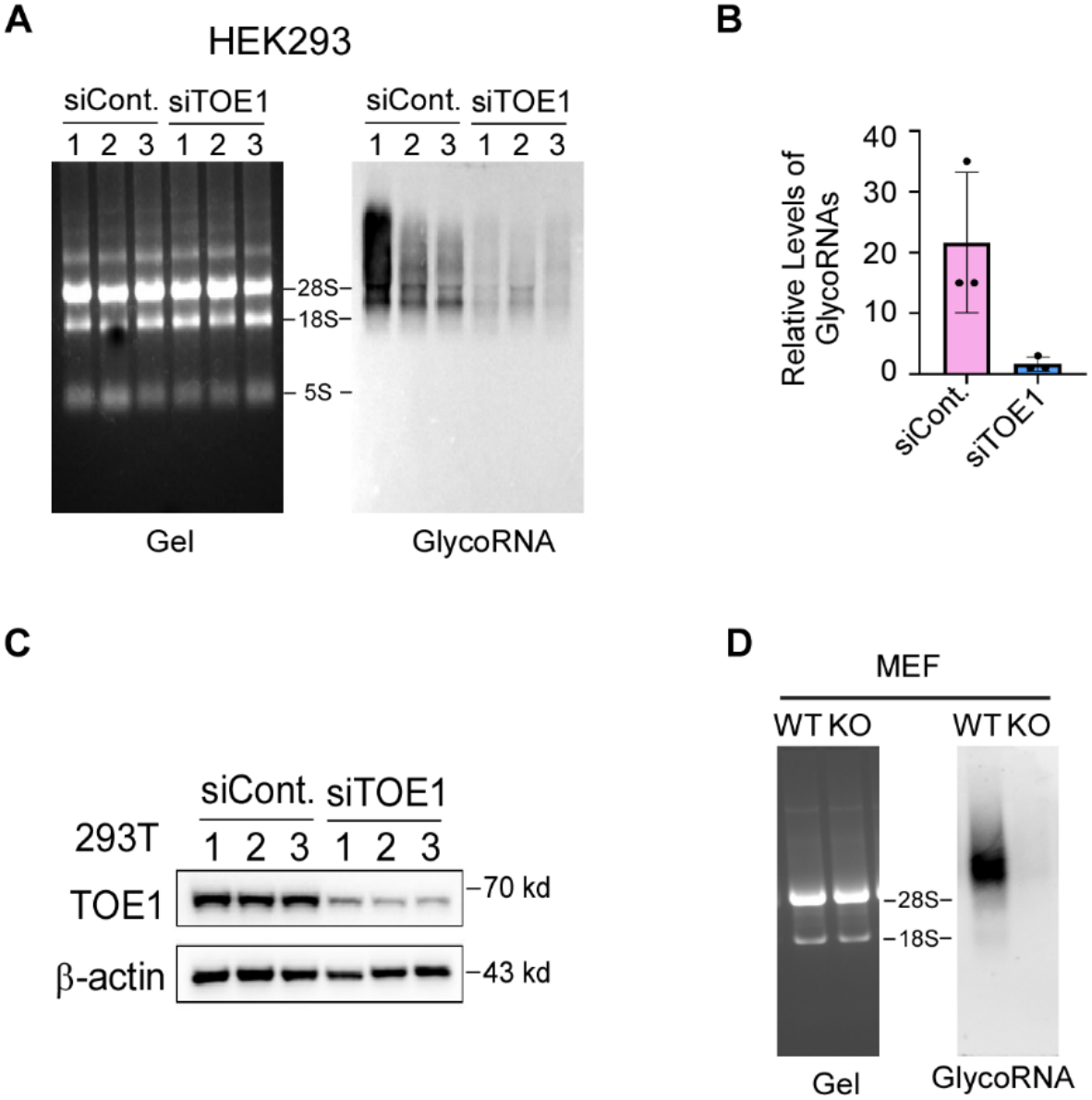
Cajal body integrity and TOE1 exonuclease activity are essential for glycoRNA biogenesis. **(A-C)** RNA gel electrophoresis and LBD analysis showing reduced glycoRNA expression following siRNA-mediated TOE1 depletion in HEK293T cells (**A**). Quantification of relative glycoRNA abundance following TOE1 knockdown (**B**) and immunoblot analysis of TOE1 expression following knockdown (**C**). **(D)** RNA gel electrophoresis and LBD analysis showing reduced glycoRNA expression in coilin-WT and coilin-KO MEFs.

**Extended Data for Figure 3.**
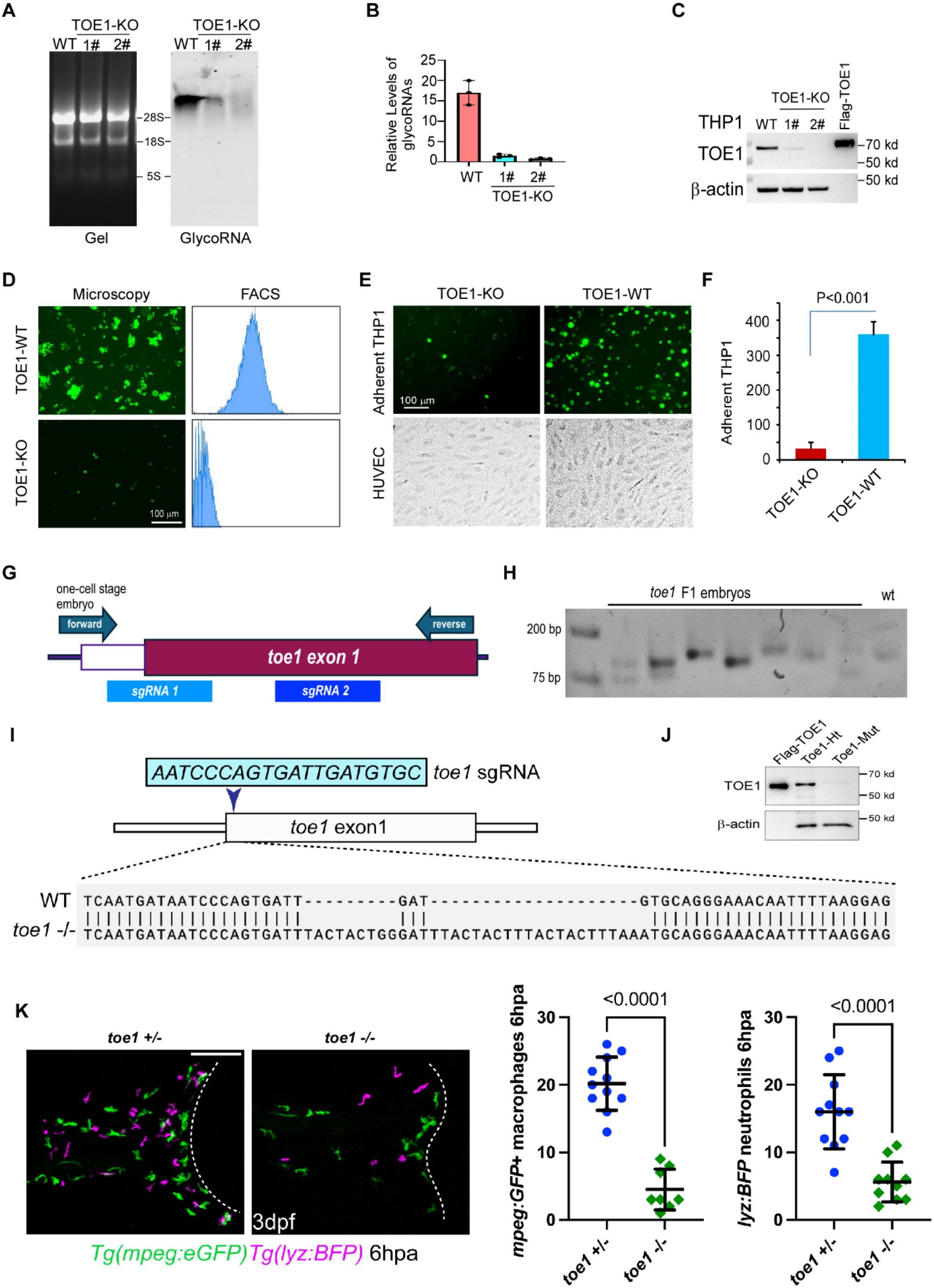
TOE1 deficiency impairs glycoRNA biogenesis, brain development and innate immune response in zebrafish. **(A-C)** RNA gel electrophoresis and rPAL analysis showing reduced glycoRNA expression following CRISPR-mediated TOE1 deletion in two independent TOE1-KO THP1 cellclones (**A**). Quantification of relative glycoRNA abundance following TOE1 knockout (**B**) and immunoblot analysis of TOE1 expression following knockout (**C**). **(D)** Representative images of Siglec-5 staining of TOE1-WT and TOE1-KO THP1 cells by microscope and FACS analysis. **(E and F)** Representative images (**E**) and quantification (**F**) showing impaired adhesion of TOE1-KO THP-1 cells to the activated HUVEC monolayers. Data are presented as mean ± SD (confirm); P < 0.001 in (**F**). **(G)** Schematic of CRISPR–Cas9 targeting of exon 1 of zebrafish *toe1* using two sgRNAs. **(H)** PCR genotyping of F1 embryos showing CRISPR-induced mutations in *toe1*. **(I)** Sequence alignment showing the insertion/deletion mutation in *toe1* compared with the wild-type (WT) allele. **(J)** Immunoblot analysis of TOE1 expression in *toe1* heterozygous (Het) and homozygous mutant (Mut) zebrafish. β-actin serves as a loading control. **(K)** Representative images and quantification of macrophage (Tg[*mpeg*], green) and neutrophil (Tg[*lyz*], magenta) recruitment following caudal fin amputation at 3 dpf. Immune cells were quantified at 6 hours post-amputation (hpa). Data are presented as mean ± SD (to be confirmed). P values are indicated in the graphs. Scale bars=20 μm.

**Extended data for Figure 4.**
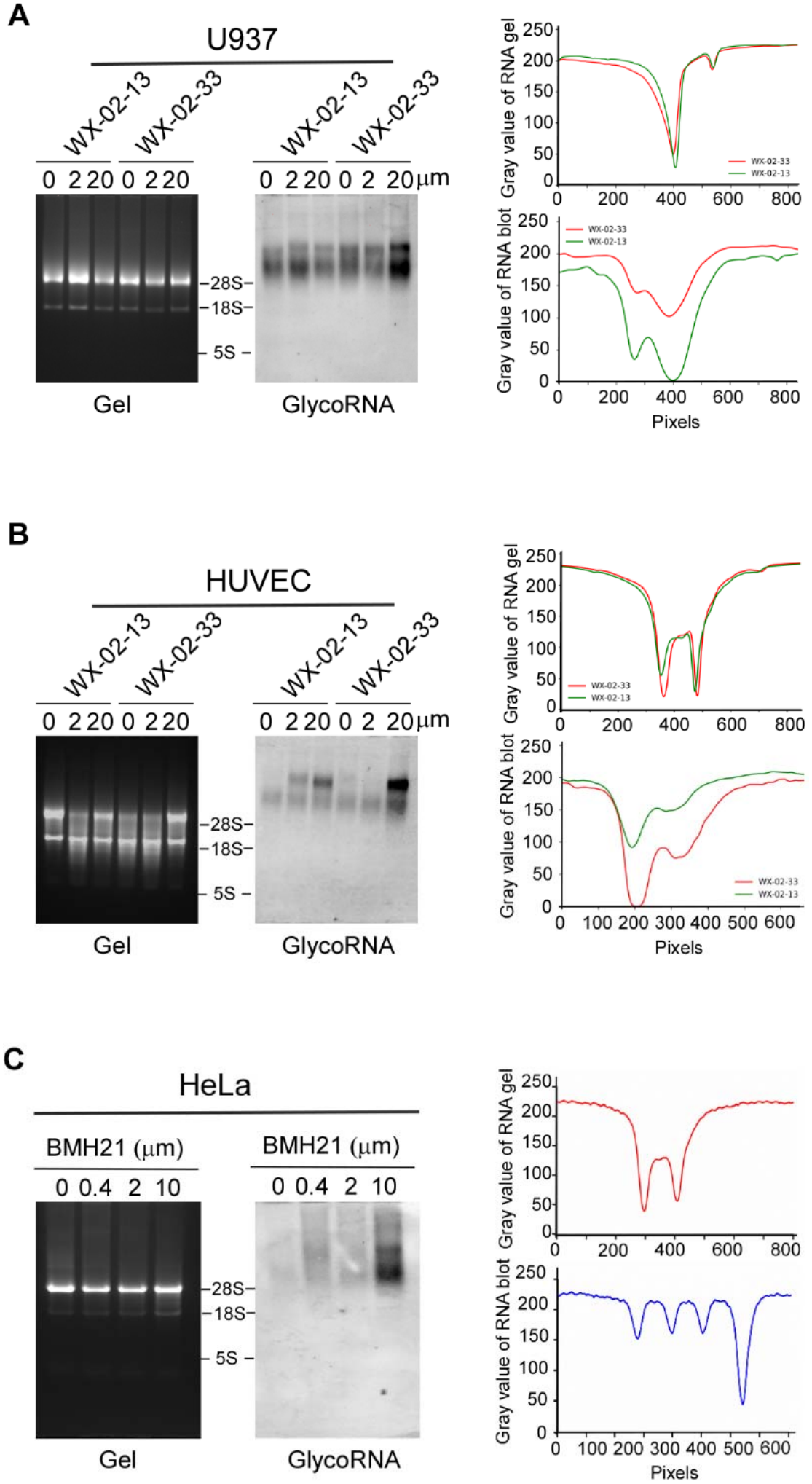
TOE1 ligand enhances glycoRNA biogenesis in a Cajal body-dependent manner. **(A&B)** RNA gel electrophoresis and lectin-based detection showing increased glycoRNA expression in U937 (**A**) and HUVECs (**B**) treated with WX-02-33 compared with WX-02-13. **(C)** RNA gel electrophoresis and LBD analysis showing that BMH21 induces glycoRNA expression in HeLa cells in a dose-dependent manner.

